# Continuous video and validated citizen science reveal limited cross-use of supplementary feeding stations by Griffon Vultures

**DOI:** 10.64898/2026.12.07.771898

**Authors:** Marcin Zydroń, Rosa Xavier, Ygal Miller, Sappir Simchi, Motti Charter

**Affiliations:** School of Environmental Sciences, Faculty of Social Sciences, University of Haifa, Mount Carmel, Haifa 3498838, Israel; Charter Group Birdcams, Shamir Research Institute, University of Haifa, Katzrin 1290000, Israel; Science Division, Israel Nature and Parks Authority, Am Ve’Olamo 3, Jerusalem 95463, Israel; Shamir Research Institute, University of Haifa, Katzrin 1290000, Israel

**Keywords:** Griffon Vulture, supplementary feeding, citizen science, site fidelity, live-streamed video, conservation monitoring

## Abstract

Supplementary feeding stations are widely used to support endangered vulture populations, but their conservation value depends on how individual birds use these resources across space and time. We combined continuous live-streamed video, archived footage, and expert-validated citizen-science observations to quantify diurnal activity, individual occurrence, and feeding-station use by Griffon Vultures (*Gyps fulvus*) at two feeding stations in Israel separated by approximately 149 km. From January 1, 2022 to December 31, 2025, we compiled 14,030 confirmed Griffon Vulture observations, including 175 individually identifiable birds. Activity patterns differed strongly between stations: observations at Hai Bar Carmel were concentrated in the afternoon, whereas observations at Hever peaked shortly after sunrise. Individual-based analyses showed a highly skewed distribution of observations, with many birds recorded infrequently and a small subset recorded repeatedly. Contrary to expectations given the high mobility of Griffon Vultures, cross-use of the two feeding stations was rare: 91 of 175 identified individuals were recorded only at Hai Bar Carmel, 82 only at Hever, and only 2 at both sites. Site-use category did not differ significantly among age classes. These findings indicate limited cross-use of the two monitored feeding stations and show that station-level counts can mask strong individual heterogeneity in resource use. For conservation management, feeding stations should be monitored not only as parts of a national network, but also as local management units whose users, timing of use, and vulnerability to local threats may differ. More broadly, this study demonstrates how continuous video and validated public participation can generate individual-level monitoring data for marked endangered birds.

## 1. Introduction

Scavenging raptors provide essential ecosystem services by rapidly removing carrion, reducing the risks of disease transmission, and contributing to nutrient cycling (Navarro and Castillo-Contreras, 2025; Santangeli et al., 2024). Among these species, vultures have experienced severe global declines due to poisoning, habitat loss, collisions with infrastructure, and reduced food availability, making them one of the most threatened avian guilds worldwide (Ogada et al., 2016). In response, conservation programs have widely implemented supplementary feeding stations to support remnant populations (Oro et al., 2008). These feeding stations can enhance survival and breeding success (Schabo et al., 2017); however, their effectiveness ultimately depends on how individuals use these resources across space and time, with vultures often relying on feeding stations only opportunistically and continuing to forage extensively on natural carcasses (Arkumarev et al., 2021).

Most evaluations of supplementary feeding stations rely on total counts or species-level observations. Such counts cannot distinguish between many individuals who use a station occasionally and a small number who use it repeatedly. Nor can they reveal whether different feeding stations are used by the same individuals or by largely separate groups of birds (García-Heras et al., 2013; van Overveld et al., 2018). However, growing evidence suggests that vulture populations may be spatially structured, with individuals concentrating their activity within distinct subregions and showing limited movement between them (Cerri et al., 2023; Morant et al., 2023; Zuberogoitia et al., 2012). Such structuring has important implications: if individuals exhibit strong site fidelity at small spatial scales, feeding stations may support semi-independent subpopulations rather than a single, well-mixed population. Understanding the extent of individual site fidelity and movement between feeding stations is therefore critical for effective conservation planning and management (García-Heras et al., 2013).

A major challenge in addressing these questions is obtaining long-term, high-resolution data on individually identifiable animals. Field observations, while valuable, are often temporally limited and may miss fine-scale activity patterns, whereas recent automated approaches can capture behavioral interactions at much finer spatial and temporal resolution (Smith and Pinter-Wollman, 2021). GPS tags provide detailed movement data but are typically limited to small sample sizes due to cost and logistical constraints (Kays et al., 2015). At the same time, citizen science has emerged as a powerful tool for biodiversity monitoring, but most initiatives focus on species-level observations and rarely enable reliable individual-level tracking (Bonney et al., 2009; Dickinson et al., 2012).

Recent advances in remote camera technology offer new opportunities to overcome these limitations. Camera traps have revolutionized wildlife monitoring, but their reliance on motion-triggered sampling introduces challenges related to imperfect detection and discrete observations (Burton et al., 2015; Steenweg et al., 2017). In contrast, continuous video systems enable non-invasive (Ronen et al., 2025), long-term monitoring with high temporal resolution, allowing more detailed characterization of behavioral dynamics and individual-level activity. Continuous wildlife video monitoring enables high-resolution behavioral observation over extended periods, but produces massive datasets that pose significant challenges for annotation and analysis, often requiring automated approaches for event detection and classification (Mounir et al., 2023).

We use a hybrid monitoring framework that combines continuous live-streamed video, viewer-contributed observations, and systematic expert validation to investigate the behavior of individually tagged griffon vultures (*Gyps fulvus*) at two feeding stations in Israel. These stations, separated by approximately 149 km, offer an opportunity to examine site use at a large spatial scale within a locally endangered population. In Israel, the Griffon Vulture is the focus of intensive conservation management, including supplementary feeding, nest protection, rehabilitation, release programs, and monitoring of marked individuals (Efrat et al., 2020). The national population remains small and vulnerable to poisoning, electrocution, collisions, food limitation, and disturbance (Choresh et al., 2019). Determining whether feeding stations are used by the same individuals or by largely separate groups is therefore directly relevant to management planning.

Using more than 14,000 confirmed Griffon Vulture observations collected during the standardized monitoring period from 2022 to 2025, we quantified diurnal activity patterns, annual occurrence of identified individuals, and individual feeding-station fidelity at the two monitored sites. Because Griffon Vultures are highly mobile and capable of long-distance movements, we expected some identified individuals to be recorded at both feeding stations, particularly juveniles and immatures, if younger birds are more exploratory than adults. We also predicted that diurnal activity patterns would differ between stations, reflecting local site conditions, provisioning schedules, roost proximity, or flight conditions. By testing these predictions, we evaluated whether individual-based video monitoring can determine whether supplementary feeding stations function as shared resources within a connected population or as locally used resources with limited cross-use.

## 2. Methods

### 2.1. Study Sites

The study was conducted at two vulture feeding stations in Israel: Hai Bar Carmel (hereafter, HBC) and Hever (hereafter, Hever). HBC is located in the Carmel region of northern Israel (32.732°N, 35.017°E), whereas the Hever feeding station is situated in the Judean Desert in south Israel. To protect a sensitive conservation site, the exact coordinates of the Hever feeding station are not disclosed. The two feeding stations are separated by approximately 149 km. Both sites are part of the Open Wings Project, which manages the locally endangered Griffon Vulture population in Israel. The project is led by the Israel Nature and Parks Authority, the Society for the Protection of Nature in Israel, and the Israel Electric Company. At both feeding stations, carcasses were generally provided during the afternoon; thus, provisioning time was broadly similar between sites.

### 2.2 Video Monitoring

Each feeding station was monitored using a closed-circuit television (CCTV) system (Hikvision, China) designed for continuous, long-term wildlife observation. This system enabled continuous, high-resolution monitoring of individually identifiable birds through a combination of citizen science and expert validation. Cameras operated continuously (24 hours per day), including nighttime monitoring using infrared illumination, and recorded high-definition video (1080p resolution at 30 frames per second).

Video footage was streamed live via the Charter Group Birdcams YouTube channel (https://www.youtube.com/c/CharterGroupBirdcams) and archived as sequential recordings in publicly accessible playlists for each site. Archived recordings enabled retrospective verification of viewer reports and systematic extraction of observation data.

### 2.3 Data Collection and Behavioral Classification

Observations were collected through a moderated citizen-science framework using continuous live-streamed video from both feeding stations. Live video feeds were broadcast on the Charter Group Birdcams YouTube channel, allowing viewers to observe vultures in real time and submit observations via the live-chat interface for each camera. Viewer reports included sightings of tagged individuals, species identifications, arrivals and departures, feeding activity, and other notable events.

Viewer reports submitted through the live-chat interface were used as a detection aid to identify periods when vultures were present at the feeding stations. These reports were treated as candidate information only and were not entered directly into the final dataset. After a viewer reported vulture activity, MZ and RX reviewed the corresponding archived video footage and systematically recorded all Griffon Vultures visible during that event, including all individually identifiable birds with readable wing tags or leg rings. Thus, the final dataset was based on expert review of the video footage rather than on unverified viewer reports.

Difficult or uncertain identifications were discussed by the reviewers and included only when both reviewers agreed that the species identity and, where relevant, the individual tag or ring code were reliable. No formal inter-observer reliability estimate was calculated because the final dataset was produced through expert verification of archived footage rather than through independent scoring of a predefined validation subset.

For each confirmed observation, the reviewers recorded the feeding station, date, time, species, and individual identity when visible. Individual identification was based on readable wing tags and/or leg rings. Records were included only when species identity and, for individual-based analyses, tag or ring code could be read confidently. We excluded records when species identity was uncertain, individual marks could not be read reliably, or multiple chat reports referred to the same visit or feeding event. After reviewing archived footage, we consolidated duplicate chat reports referring to the same visit or feeding event into a single confirmed observation.

A confirmed observation was defined as a verified detection of a Griffon Vulture at a feeding station. In most cases, vultures landed at a feeding station once per day, fed rapidly, and departed within approximately 30 minutes. Therefore, each confirmed landing or feeding event was treated as a single observation. If the same individually identifiable bird was recorded again at the same station on a different day, this was treated as a new observation. Observations of untagged Griffon Vultures were retained for analyses of overall activity but were excluded from analyses requiring individual identification, such as site fidelity, annual individual counts, age-class analyses, and observation frequency per individual.

The monitoring system was designed primarily for Griffon Vultures. Observations of other vulture species were incidental. Cinereous Vultures (*Aegypius monachus*) were recorded infrequently and were not individually identifiable because they lacked wing tags or other individual markings. Egyptian Vultures (*Neophron percnopter*us) were observed at the feeding stations but were not systematically monitored and were excluded from the dataset because reliable individual identification from their smaller color rings was not possible from the video footage. Therefore, all individual-based analyses were restricted to Griffon Vultures.

### 2.4 Statistical Analysis

For diurnal activity analyses, confirmed Griffon Vulture observations were aggregated by hour and feeding station. Because individual vultures typically visited a feeding station once per day and remained for a short period, usually less than 30 minutes, hourly aggregation reduced the likelihood of counting the same visit more than once within the same hourly interval. However, because the same individuals could be recorded on multiple days, these analyses were interpreted as patterns of feeding-station activity rather than as fully independent movement events for individual animals. Differences in hourly activity distributions between feeding stations were tested using a chi-square test of independence, with Cramér’s V used as an effect size. The chi-square test assessed differences in the overall distribution of observations across hourly intervals, whereas the station-day analysis tested whether the timing of activity differed between sites after reducing the influence of repeated observations within days. To reduce the influence of unequal numbers of observations among days, we also conducted a daily-level sensitivity analysis. For each feeding station and date, we calculated the mean observation time, producing one value per station-day. Daily mean observation times were then compared between feeding stations using a Mann–Whitney U test because the data were not normally distributed.

Annual trends in the number of individuals were assessed descriptively by calculating the number of unique identified Griffon Vultures recorded per year at each feeding station. The distribution of observations per individual was examined descriptively to assess variation in individual contribution to the dataset. Site use was evaluated at the individual level by classifying each identified Griffon Vulture as recorded only at Hai Bar Carmel, only at Hever, or at both feeding stations. To assess whether apparent feeding-station fidelity was influenced by rarely observed individuals, this classification was repeated after restricting the dataset to individuals recorded at least 5, 10, and 25 times.

Age class was assigned using ringing records linked to individual tag or ring codes. For birds marked as nestlings or first-year birds, age was based on known ringing data; for birds marked later, age was assigned using plumage characteristics recorded at the time of ringing. Birds were classified as juveniles (1–3 years), immatures (4–5 years), or adults (≥6 years), reflecting delayed maturity and adult plumage development in Griffon Vultures. Individuals with records indicating only that they hatched before a given year were classified as adults when the minimum possible age exceeded the adult threshold. Birds whose age could not be reliably assigned were excluded from age-based analyses. For individual-level age analyses, each bird was assigned to the age class corresponding to its first confirmed observation during the standardized monitoring period.

Cameras were installed and operated continuously at both feeding stations, but standardized data collection for the present study began only after the monitoring protocol and archive-review process were consistent across both sites. Therefore, although some observations were available from November 2021, comparative analyses were restricted to the standardized monitoring period from January 1, 2022 to December 31, 2025. Observations collected before this standardized period were not used in comparative analyses because archive completeness and review effort were not equivalent between the two feeding stations. Statistical significance was assessed at α = 0.05. All statistical analyses were conducted in SPSS Statistics 29.0.2 (IBM Corp., Armonk, NY, USA).

## 3. Results

### 3.1 Data overview

During the standardized monitoring period from January 1, 2022 to December 31, 2025, we recorded 14,030 confirmed Griffon Vulture observations across the two feeding stations. Most observations were recorded at Hai Bar Carmel (HBC; n = 12,827), with fewer observations at Hever (n = 1,203). Of these Griffon Vulture observations, 175 individuals were identified based on wing tags and/or rings. A substantial proportion of observations involved untagged Griffon Vultures (n = 4,507; 32%), which were retained for analyses of overall activity but excluded from individual-based analyses. In addition to the Griffon Vulture dataset, incidental Cinereous Vulture observations were recorded during the study period (n = 60; 34 at HBC and 26 at Hever), but these records were not included in the analyses because individuals were not identifiable.

### 3.2. Activity patterns

At HBC, activity rose gradually through the morning, peaked in the afternoon, and then declined sharply toward evening. Nearly half of all observations (49.9%) were concentrated between 14:00 and 16:00. In contrast, activity at Hever peaked shortly after sunrise, with 42.7% of observations occurring between 06:00 and 07:00, followed by a rapid decrease over the course of the day and minimal activity in the afternoon. The hourly distribution of observations differed strongly between feeding stations (χ²₁₄ = 3386.05, N = 14,030, p < 0.001), with a large effect size (Cramér’s V = 0.491). HBC observations were concentrated in the afternoon, whereas Hever observations were concentrated in the early morning. This difference remained evident when observations were summarized at the daily level. Daily mean observation time differed significantly between feeding stations, with activity occurring later at HBC than at Hever (HBC median = 15.19 h, n = 551 station-days; Hever median = 9.46 h, n = 174 station-days; Mann–Whitney U = 13,582.5, Z = - 14.264, p < 0.001). Together, these results demonstrate strongly contrasting diurnal activity patterns, with HBC characterized by afternoon activity and Hever by early-morning activity.

**Figure 1.**
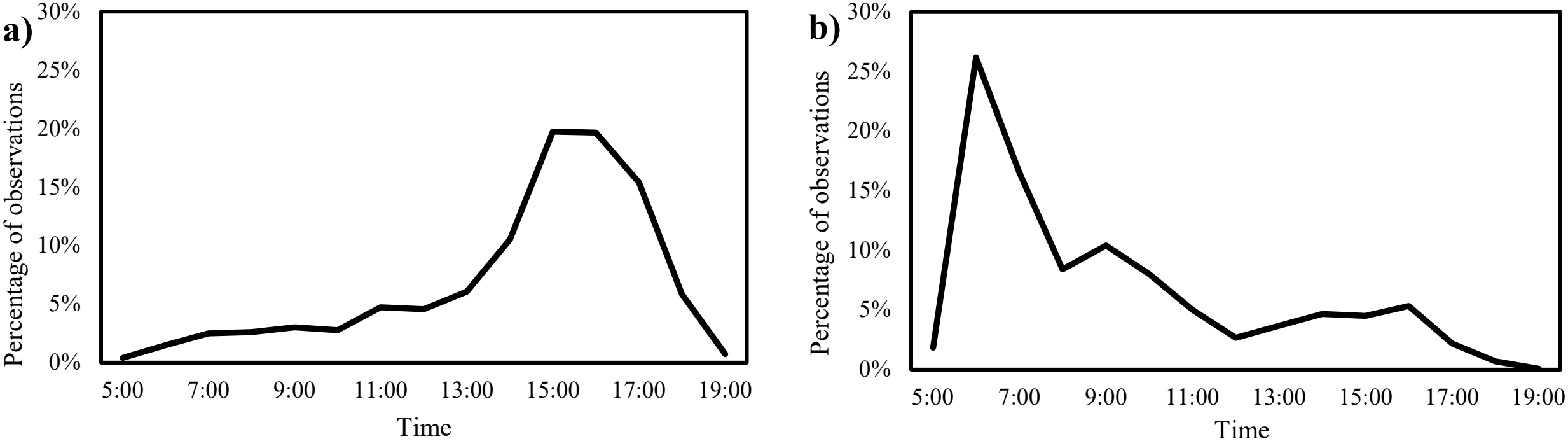
Diurnal activity patterns of Griffon Vultures at two feeding stations during the standardized monitoring period: (a) Hai Bar Carmel (HBC; n = 12,827 observations) and (b) Hever (n = 1,203 observations). Values represent the percentage of confirmed Griffon Vulture observations recorded in each hourly interval.

### 3.3. Temporal trends in individual occurrence

The number of identified griffon vultures differed markedly between feeding stations and across years (Figure 2). The number of identified individuals at HBC increased from 39 in 2022 to a peak of 56 in 2024, then declined slightly to 50 in 2025. In contrast, Hever peaked in 2022 with 65 identified individuals, followed by lower values in 2023–2025. Because annual differences may reflect variation in local attendance, detection, or monitoring conditions, we interpreted these patterns descriptively rather than as population trends.

**Figure 2.**
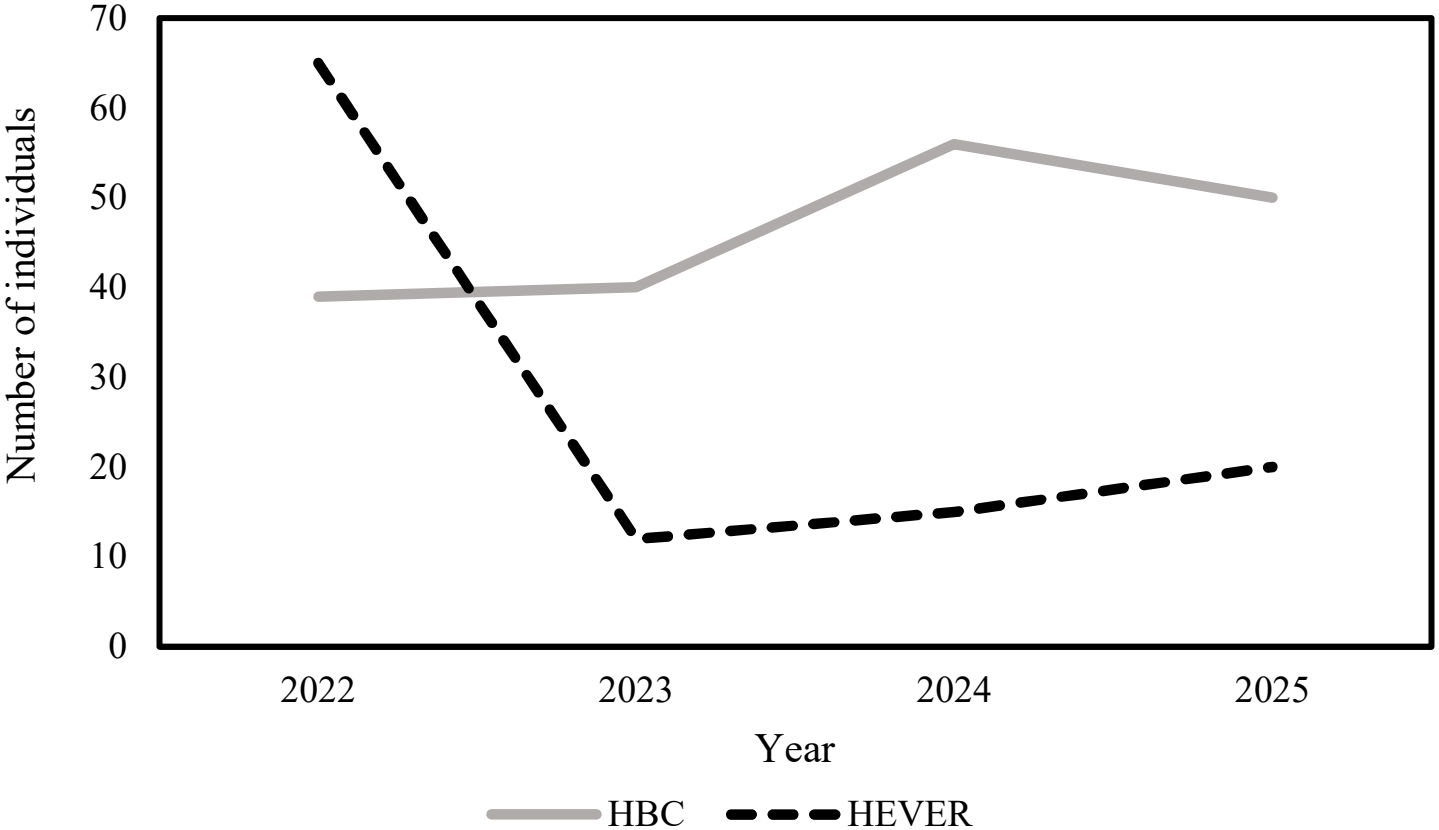
Annual number of identified Griffon Vultures recorded at two feeding stations (HBC and Hever) from 2022 to 2025. Values represent the number of unique individuals recorded at each station each year and should not be interpreted as population estimates.

### 3.4. Distribution of observations among individuals

The distribution of observations per individual was highly skewed, with most vultures recorded fewer than 25 times (Figure 3), whereas a small number of individuals were observed much more frequently. This indicates that a limited subset of individuals contributed disproportionately to the total number of observations.

**Figure 3.**
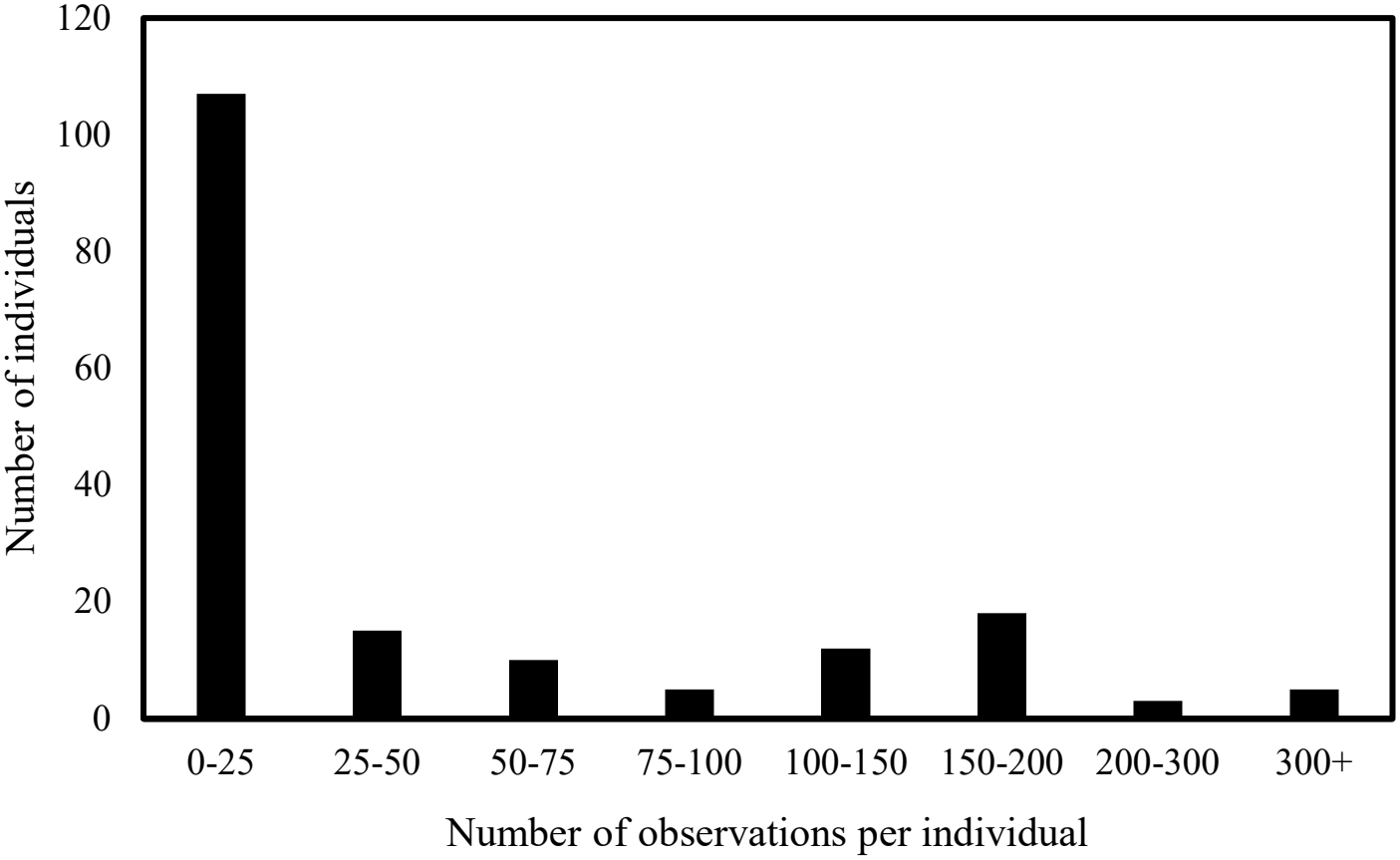
Distribution of observations per individual tagged griffon vulture (n = 175). Bars represent the number of individuals within each observation frequency class.

### 3.5 Site fidelity and age-related patterns

The vast majority of identified Griffon Vultures showed strong apparent feeding-station fidelity: 91 of 175 individuals were recorded only at HBC (52.0%), 82 only at Hever (46.9%), and only 2 at both feeding stations (1.1%; Figure 4). Contrary to the expectation that a highly mobile scavenger might use both feeding stations, cross-site use was rare.

**Figure 4.**
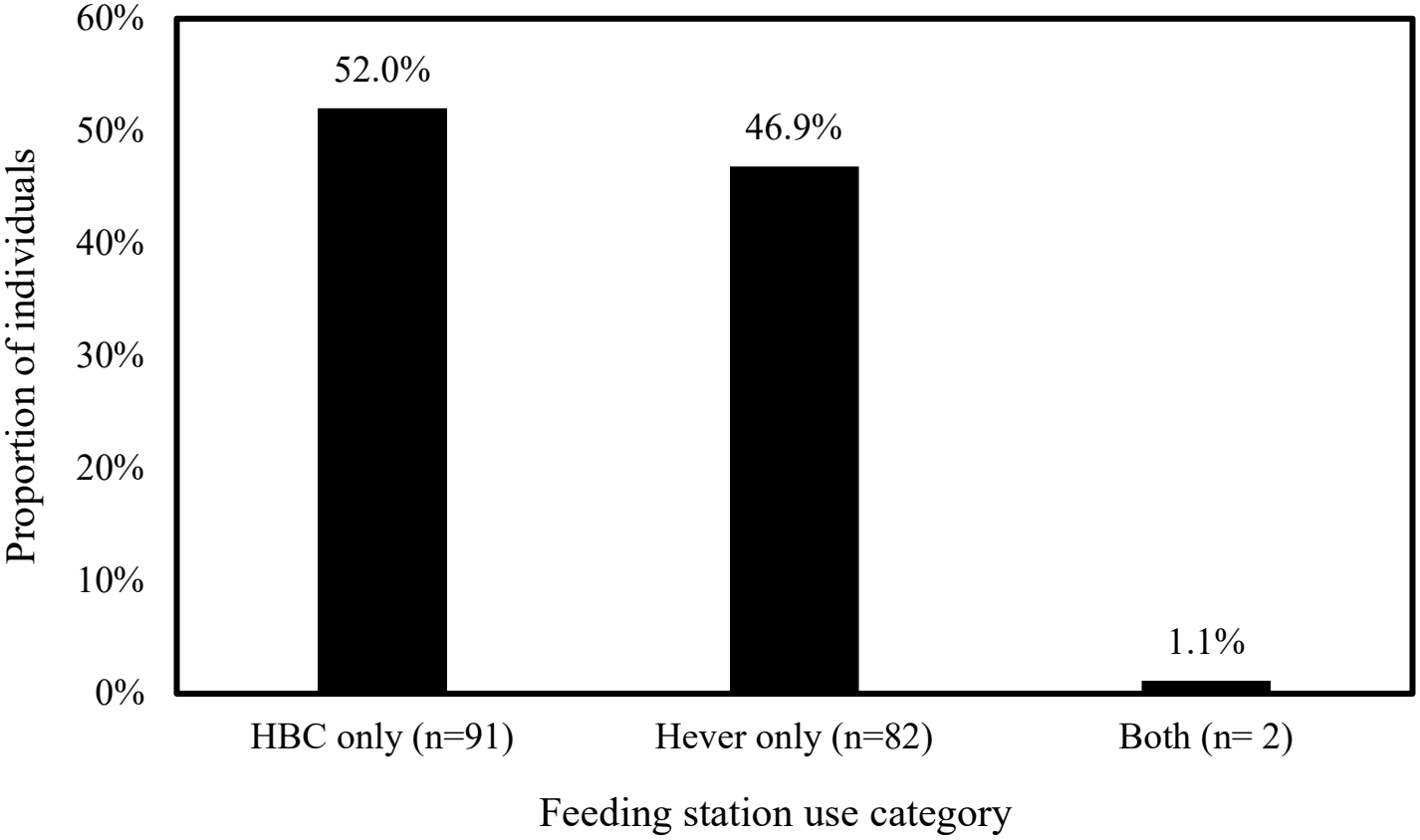
Apparent feeding-station fidelity of identified Griffon Vultures at two feeding stations. Bars represent the proportion of individuals recorded exclusively at HBC, exclusively at Hever, or at both feeding stations (n = 175).

To test whether apparent site fidelity was driven by individuals recorded only rarely, we repeated the site-use analysis after restricting the dataset to individuals recorded at least 5, 10, and 25 times. Limited cross-site use remained evident across all thresholds: only two individuals were recorded at both feeding stations among birds recorded at least 5 times and at least 10 times, and only one individual was recorded at both stations among birds recorded at least 25 times (Table S1). Thus, the low level of cross-site use was robust to excluding rarely recorded individuals.

Among individuals with known age class, site-use category did not differ significantly among juveniles, immatures, and adults (χ²₄ = 4.39, N = 163, p = 0.356; Figure 5). Individuals in all age classes were rarely recorded at both feeding stations: only one juvenile, no immatures, and one adult were recorded at both sites. Because only two individuals were recorded at both feeding stations, statistical power to detect age-related differences in cross-site use was limited, and this result should be interpreted cautiously.

**Figure 5.**
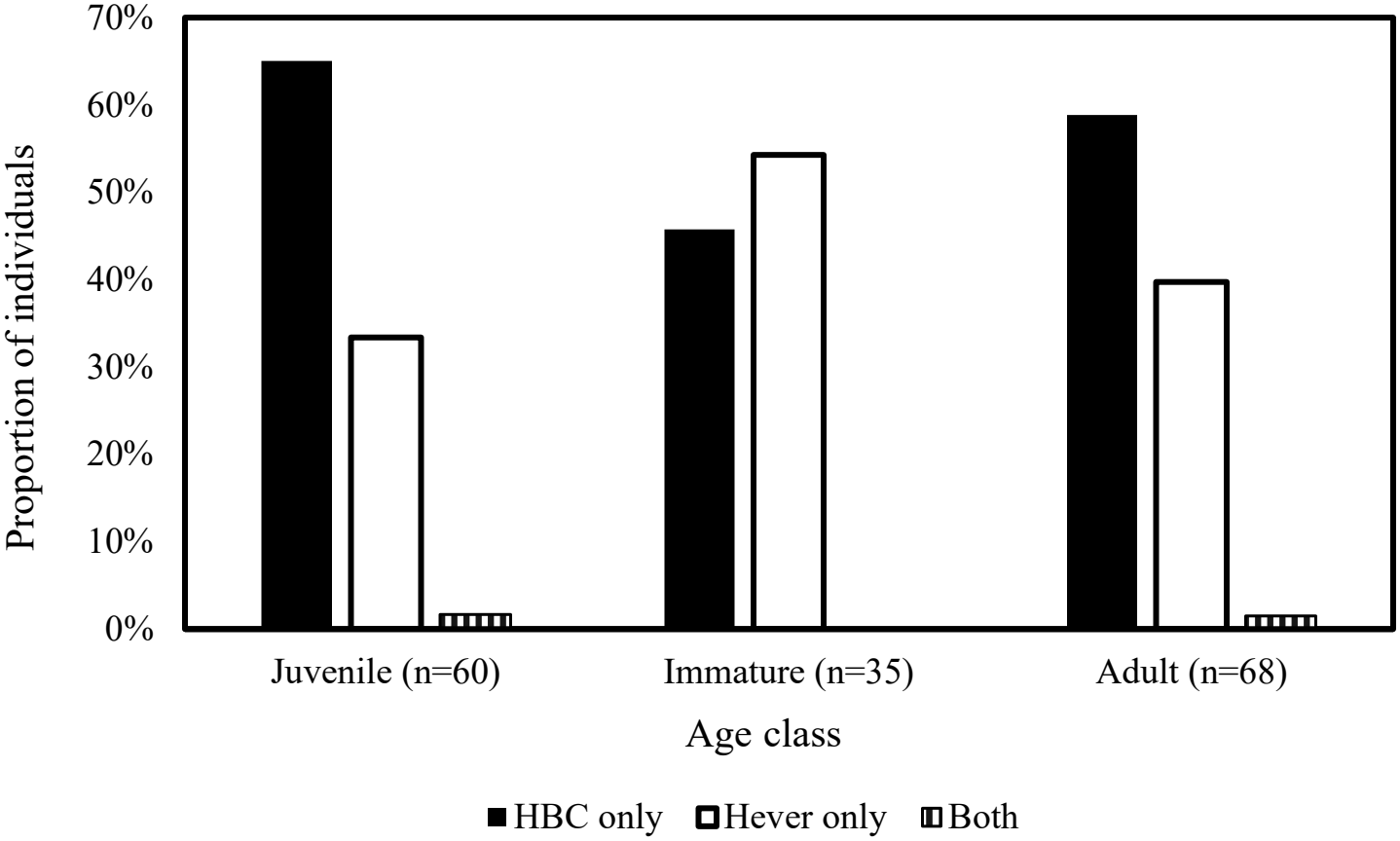
Feeding-station use category by age class in individually identified Griffon Vultures with known age. Bars show the proportion of juveniles (n = 60), immatures (n = 35), and adults (n = 68) recorded only at HBC, only at Hever, or at both feeding stations.

## 4. Discussion

This study demonstrates pronounced spatial and temporal structuring in the use of supplementary feeding stations by a locally endangered population of griffon vultures. Using continuous video monitoring combined with validated citizen-science observations, we show that individuals did not treat the two feeding stations as interchangeable resources. Instead, activity was strongly site-specific: Hai Bar Carmel exhibited a pronounced afternoon activity peak, whereas Hever showed a sharp early-morning peak. At the individual level, site fidelity was strikingly high, with only two of 175 identified griffon vultures recorded at both feeding stations, despite the multi-year monitoring period. Together, these findings suggest that supplementary feeding stations separated by approximately 149 km may support largely distinct population segments rather than a single freely mixing population. Consistent with our results, a GPS-based study found that Griffon vultures concentrate their activity within distinct subregions, with limited movement between them (Spiegel et al., 2015). This has important implications for how conservation managers evaluate the demographic role, connectivity, and resilience of feeding-station networks in endangered scavenger populations (Navarro et al., 2026; Reznikov et al., 2024; Schabo et al., 2017).

The extremely limited interchange between feeding stations is notable given the high mobility of Griffon Vultures and their capacity to travel long distances while foraging. Contrary to our expectation that their high mobility would lead to measurable cross-use of two feeding stations separated by approximately 149 km, only two of 175 identified individuals were recorded at both sites. This result indicates that repeated use of both monitored feeding stations was uncommon during the study period. Instead, feeding-station use was strongly site-specific, with Hai Bar Carmel and Hever used by largely distinct sets of identified birds. This finding does not imply an absence of movement across the broader landscape, because individuals may have used unmonitored feeding stations, natural carcasses, roosts, or breeding areas outside the camera network. Rather, it shows that repeated use of both monitored feeding stations was rare during the study period.

Although vultures are often assumed to move broadly across landscapes in response to carrion availability, our results indicate that repeated use of predictable feeding sites can be highly localized. This pattern is consistent with the idea that large scavengers may develop spatially structured foraging routines around familiar resource patches, roosting areas, breeding colonies, or regional movement corridors (Cerri et al., 2023; García-Ripollés et al., 2011; Morant et al., 2023). The strong site fidelity observed here therefore suggests that feeding-station use may be shaped not only by flight capacity but also by behavioral memory, social information, local resource predictability, and landscape-scale barriers or preferences, with vulture movement decisions known to depend on a balance among personal information, social cues, dominance relationships, and environmental flight conditions (Harel et al., 2017; Monsarrat et al., 2013; Sassi et al., 2024; van Overveld et al., 2018). Therefore, the site-fidelity pattern reported here should be interpreted specifically as fidelity to the two monitored feeding stations, not as a complete description of landscape-scale movement.

The absence of a significant age effect on site-use category suggests that the strong apparent feeding-station fidelity observed here was not driven primarily by age-specific behavior. Juveniles and immatures are often expected to be more exploratory than adults, whereas adults may be constrained by breeding territories, colony fidelity, or established foraging routines (Krüger et al., 2014; Margalida et al., 2016; Tobajas et al., 2024). However, in this study, juveniles, immatures, and adults all showed similarly low use of both feeding stations. This pattern may indicate that spatial segregation emerges early or is rapidly reinforced once individuals begin using feeding stations. Such a pattern could arise if young birds acquire information about site-specific foraging opportunities from conspecifics, if regional release or natal origins influence later use of feeding stations, or if individuals primarily associate with a local social group (García-Macía et al., 2023; Harel et al., 2017; Tobajas et al., 2024). Future work linking camera-based observations with ringing histories, breeding colony origin, and GPS tracking would help determine whether site fidelity reflects natal origin, colony affiliation, learned foraging traditions, or environmental constraints.

The contrasting diurnal activity patterns between HBC and Hever indicate that feeding stations differed not only in which individuals used them but also in when they were used. At HBC, observations accumulated through the morning and peaked in the afternoon, whereas activity at Hever was concentrated shortly after sunrise. Because carcasses were generally provided during the afternoon at both feeding stations, the contrasting diurnal activity patterns are unlikely to reflect provisioning time alone. Instead, they may reflect site-specific variation in roost proximity, local topography, thermal development, wind conditions, human disturbance, social information transfer, carcass-discovery dynamics, or the spatial relationship between feeding sites and breeding or roosting area (García-Jiménez et al., 2018; Harel et al., 2017; Monsarrat et al., 2013; Thedin et al., 2024).

The contrasting diurnal activity patterns between feeding stations were not simply attributable to differences in carcass provisioning schedules, as carcasses were generally provided in the afternoon at both sites. The early-morning peak at Hever, compared with the afternoon peak at HBC, was therefore unlikely to be explained solely by carcass provisioning schedules and may instead reflect site-specific differences in roost proximity, disturbance, topography and soaring conditions, social information transfer, or carcass-discovery patterns, all of which can influence vulture foraging movements and use of feeding sites (Cortés-Avizanda et al., 2016; Harel et al., 2017; Monsarrat et al., 2013)

The early-morning peak at Hever may also indicate that some individuals used the area as, or near, an overnight roost before departing later in the day, consistent with evidence that Griffon Vulture movements can concentrate around roosting/nesting sites and that communal roosting is an important social context in this species (Cerri et al., 2023; Sharma et al., 2023). In contrast, the afternoon peak at HBC may reflect later arrivals after morning soaring conditions develop or after birds commute from other areas, consistent with GPS-tracking evidence that Eurasian Griffon Vultures concentrate their hourly and daily movements in the middle of the day, when thermal updraft availability is higher and foraging activity is favored (García-Ripollés et al., 2011). These temporal differences emphasize that feeding-station management should consider not only the number of individuals detected but also the timing of site use, because temporal activity can influence detectability, competition, food access, and exposure to threats.

The highly skewed distribution of observations across individuals offers additional ecological insight. Most tagged vultures were recorded infrequently, whereas a small subset contributed disproportionately to the total number of observations. Such heterogeneity is common in animal populations, where individuals differ in boldness, competitive ability, energetic state, social status, breeding condition, or dependence on predictable anthropogenic resources (Araújo et al., 2011; Bolnick et al., 2003; Toscano et al., 2016). For conservation, this means that total counts at feeding stations may overestimate population-level benefit if repeated visits are dominated by a subset of recurrent users. A relatively small number of frequent users may obtain a large share of the resource, while many individuals may use the stations only occasionally or rely primarily on other food sources (García-Heras et al., 2013). This distinction is important because the apparent success of a feeding station, based on total visit numbers, may overestimate its population-wide importance if visits are dominated by repeated observations of the same individuals. Individual-based monitoring is therefore essential for evaluating whether supplementary feeding supports broad population recovery or primarily subsidizes a subset of recurrent users.

These findings have direct implications for conservation management. Supplementary feeding stations are often embedded in regional conservation strategies designed to buffer endangered vulture populations against food limitation, poisoning risk, and unpredictable carrion availability (Cortés-Avizanda et al., 2010; Oro et al., 2008; Schabo et al., 2017). However, if feeding stations function as spatially distinct management units, local failures cannot necessarily be compensated for by assuming rapid redistribution of individuals from other stations. For example, reduced food availability, poisoning events, disease outbreaks, disturbance, or infrastructure hazards near one feeding station could disproportionately affect the subset of birds that repeatedly use that site, given that poisoning, collisions, electrocution, and other anthropogenic mortality sources are major drivers of vulture declines and can cause concentrated local mortality events (Boshoff et al., 2011; Ives et al., 2022; Ogada et al., 2016). Management should therefore evaluate each station not only as part of a national network but also as a local resource used repeatedly by a largely distinct subset of individuals. This may require station-specific monitoring, adaptive provisioning, local threat mitigation, and explicit assessment of connectivity among feeding sites (Cerri et al., 2023; López-López, et al., 2014; Moreno-Opo et al., 2015).

At the same time, strong site fidelity can offer conservation opportunities. Predictable use of specific feeding stations by identifiable individuals enables targeted monitoring of survival, recruitment, health, injury, tag loss, and changes in site attendance over time. Because many endangered vulture populations are small and intensively managed, the ability to track individuals non-invasively can improve detection of changes in abundance, survival, recruitment, and site use, thereby supporting timely conservation responses (Gerber and Gilbert, 2026; McClintock and White, 2009). For example, the sudden disappearance of frequent users, shifts in the age structure of visitors, or changes in the proportion of untagged individuals could indicate mortality events, recruitment pulses, changes in breeding success, altered movement patterns, or changes in food availability elsewhere (Clutton-Brock and Sheldon, 2010; McClintock et al., 2019; Sanz-Aguilar et al., 2017). Thus, continuous video-based monitoring could complement conventional field surveys, ringing programs, carcass monitoring, and GPS telemetry.

A major contribution of this study is methodological. By combining live-streamed video, archived footage, public participation, and expert validation, we show that citizen science can generate high-resolution individual-level data rather than only species-level occurrence records (Dickinson et al., 2010; Pocock et al., 2018). In contrast, the framework used here retains the scalability and public-engagement benefits of citizen science while maintaining data quality through verification of archived footage (Johnston et al., 2021; McClintock et al., 2019; Sullivan et al., 2014). The approach is especially valuable for endangered, marked, or individually identifiable species that repeatedly visit predictable locations. Mark-resight and individual-based monitoring methods rely on repeated observations of known individuals, and predictable feeding sites can concentrate vulture activity and generate repeated site use, making them suitable for demographic and behavioral monitoring (García-Heras et al., 2013; McClintock et al., 2019; McClintock and White, 2009). More broadly, this model could be applied to other conservation contexts, including raptor feeding sites, colonial breeding sites, mammal waterholes, seabird colonies, and rehabilitation-release programs.

Nevertheless, several limitations should be considered. First, observations were restricted to two feeding stations and therefore represent feeding-station use rather than full movement ecology. Individuals recorded at only one station may have used other unmonitored feeding sites, natural carcasses, roosts, or breeding areas outside the camera network (López-López, et al., 2014; Monsarrat et al., 2013). Second, only tagged or otherwise identifiable individuals could be included in site-fidelity analyses, whereas untagged birds accounted for a substantial proportion of observations. If tagged and untagged birds differ in age, origin, behavior, or survival, estimates of individual site fidelity may not fully represent the entire population (Morant et al., 2023; Sanz-Aguilar et al., 2017; Tobajas et al., 2024). Third, monitoring effort and data completeness varied during the earliest years, leading to the exclusion of early observations from some analyses. Although this was necessary to ensure comparability between sites, longer standardized time series will be important for assessing whether the patterns reported here remain stable through time. Fourth, camera-based observations record presence at feeding stations but do not directly quantify absence from the surrounding landscape, flight paths, or unsuccessful visits. Integration with GPS telemetry, genetic assignment, colony monitoring, and standardized food-provisioning records would allow stronger inference about the mechanisms underlying site fidelity (Kays et al., 2015; Moreno-Opo et al., 2015; Palsbøll et al., 2007).

Continuous video monitoring combined with expert-validated public observations revealed strong individual heterogeneity, contrasting diurnal activity, and limited cross-use of two supplementary feeding stations by marked Griffon Vultures. These findings show that total station counts can obscure whether feeding sites are used by many individuals occasionally or by a smaller number of recurrent users, as individual-level studies have shown asymmetric and repeatable use of predictable feeding resources by vultures (García-Heras et al., 2013; van Overveld et al., 2018). For endangered vulture populations, individual-based monitoring can improve assessment of feeding-station networks, identify locally dependent groups of birds, and support more adaptive conservation management (McClintock and White, 2009; Moreno-Opo et al., 2015). Future work integrating video monitoring with GPS tracking, ringing histories, provisioning records, and colony-origin data will be necessary to determine whether apparent feeding-station fidelity reflects natal origin, social learning, roosting structure, or broader landscape constraints (Harel et al., 2017; Kays et al., 2015; Palsbøll et al., 2007).

## Ethical approval and permits

This study was based on remote video monitoring of free-living birds and did not involve capture, handling, or experimental manipulation by the authors. Camera installation and operation were conducted under authorization from Israeli Nature and Parks Authority /43091. Exact coordinates of the Hever feeding station are withheld to protect a sensitive conservation site.

## Author contributions MZ and RX contributed equally to this work

MC conceived the study. MC, MZ, and RX designed the monitoring and data-collection framework. MZ and RX reviewed the live-streamed and archived video footage, verified observations, and compiled the observation dataset. YM and SS provided project support, field coordination, and ringing or monitoring information. MC analyzed the data and wrote the first draft of the manuscript. All authors contributed to interpretation of the results, reviewed and edited the manuscript, and approved the final version.

## Data availability

Video footage from both feeding stations was streamed and archived on the Charter Group Birdcams YouTube channel. Archived recordings are publicly available through the site-specific playlists listed below:

Hai Bar Carmel: https://www.youtube.com/watch?v=4ZePnFhVXbU&list=PLuApmwrusODZq1JaI8l8-wvHgO4o4dPSv

Hever: https://www.youtube.com/watch?v=RQqWeGBDL70&list=PLuApmwrusODZj3gNR7hiQwo6QGwBNL4oh

## Acknowledgment

We thank Ohad Hatzofe, Avishai Bar-on and Shay Rosenzweig for help with the vulture stations and Amir Ezer for assistance with the video fieldwork. The Open Wings Project, led by the Israel Nature and Parks Authority, the Society for the Protection of Nature in Israel, and the Israel Electric Company supported this study.

